# Microglia Data Refinement (MDR): An automated MATLAB pipeline for high dimensional microglia morphological analysis

**DOI:** 10.64898/2026.12.22.776218

**Authors:** Sharada L. Narayanan, Anne K. Gormaley, Collin Preszler, Alberto L. Vazquez, X. Tracy Cui

## Abstract

Microglia implement diverse functions in the brain ranging from homeostatic surveillance to synaptic pruning to pathogen phagocytosis. These functional states are reflected in their dynamic morphological features observed via immunohistochemical (IHC) tissue staining. However, extracting the individual cells and their processes is time intensive and often a chokepoint for analyzing large data sets. To overcome this challenge, we have developed Microglia Data Refinement (MDR), an automated MATLAB platform that allows for batch processing of 2D microglia imaging data. MDR isolates individual cells and extracts 18 morphological features. Here we provide a step-by-step guide to implementing the data analysis pipeline. We used a simulated noise validation to demonstrate the resilience of the pipeline. Furthermore, we demonstrate how MDR was used to implement high dimensional clustering of different morphological states in response to acute and chronic microelectrode array implantation. Overall, the MDR platform is tool that can be widely applied to enable high throughput analysis of microglia morphology.

## Intro

For much of the history of neuroscience, neurons were regarded as the brain’s primary – and perhaps only – functional cells.^1^ Rudolf Virchow of Germany is widely credited as the discoverer of glia in the 1840s and 50s when he demonstrated through microscopy that neurons are connected in a matrix of connective tissue he coined “nervenkitt” or “nerve-putty”, later translated into “neuroglia.”^1–3^ Even Cajal who revolutionized the study of brain cells with his and Golgi’s staining methods was not able to properly visualize microglia and labelled them vaguely as “third element” and hypothesized them to be framework and insulation for neurons.^1–3^ Microglia were not identified as a distinct neuroglial cell type until 1919 when Pio del Rio-Hortega, student and later academic rival of Cajal, invented the ammoniacal silver carbonate method which allowed clear visualization of microglia and oligodendrocytes.^1–3^ He observed how they changed shape, activated, and migrated towards sites of injury and diseases, and correctly inferred that microglia act as the brain’s macrophages.^1^

As techniques and pedagogy in cell biology improved, the first microglial culture system was developed in 1986 and was responsible for the explosive growth in microglia research across the globe.^4^ In 1998, researchers invented the Iba-1 antibody label which stains for the Iba-1 calcium binding protein found only in microglia, macrophages, and some dendritic cells. Among other uses, this allowed for visualization of microglia in tissue samples.^5^ In 2000, the CX3CR1-GFP recombinant mouse model was developed. CX3CR1 is the receptor for the chemokine fractalkine (CX3CL1) and regulates immune cell responses. Like Iba-1, it is expressed in microglia and other cells including monocytes and subsets of NK and T cells.^6–8^ This development enabled live imaging of microglia in the brain using 2-photon imaging. These two technologies are the current most widely used methods for studying microglia form and function. Developments in technology and accessibility of that technology accompany scientific discoveries and advances in human knowledge. Through rigorous application of these tools, it is now widely known that microglia are the brain’s resident immune cells and play a critical role in brain health by surveilling the parenchyma, clearing pathogens, pruning synapses, and modulating inflammatory signaling.^1,9^ They are also central to neurodegenerative diseases such as Alzheimer’s and Parkinson’s, where their ability to phagocytose pathological protein aggregates, like amyloid-beta and alpha-synuclein, is crucial. Their dysfunction in these chronic inflammatory states is implicated as a possible mechanism for disease progression.^9^

Microglia exhibit distinct morphological states that reflect their functional roles. While technologies like spatial transcriptomics and neurochemical sensing are crucial and provide exciting information on the biochemical environment of the brain, microglia morphology also remains a rich and under-explored source of biological data. Cajal himself stated in the preface to the 1909 revised French edition of “Histologie du système nerveux de l’homme & des vertébrés” that “[cellular] form—with its instability, mobility, and perpetual metamorphoses—is, in a sense, the material and solely tangible manifestation of the intimate cellular activity that otherwise eludes our senses…The explanation for the form is thus to be found entirely in its past or present functioning.”^10^ Traditionally the morphological states of microglia have been divided into two distinct categories: homeostatic/surveilling or activated/amoeboid. Recent works have expanded this categorization further to include a separate category for rod-like morphology.^11–13^ However, with the support of spatial transcriptomics, it is now clear that microglia states are a continuum rather than a discrete binary.^14^ Indeed, the field is shifting towards viewing the phenotypical state of microglia as continuous model of activation that is dynamic and context-dependent.^15^

In addition to often being limited to the binary distinction of ameboid vs ramified, traditional manual classification methods of microglia are time-consuming, subjective, and prone to error. Machine learning and similar data-driven approaches offer a promising solution by enabling precise, high-throughput, and objective analysis of microglial morphology. There are a growing number of approaches that use machine learning or other data science techniques to classify cells, but many require manual mask curation, which creates a substantial bottleneck, or offer a small feature-set, limiting the classification algorithm to simple categories. Crucially, effective machine learning and data science models require large volumes of high-quality and high-dimensional data. Reddaway et al. efficiently summarizes many of the different attempts to classify microglia morphologies in a scientifically rigorous manner.^16^ Manual classification uses a trained human being to classify images into categories based on a set of criteria. Unsurprisingly, this technique is highly subjective and difficult to keep consistent across researchers. This technique makes identification of more subtle morphological state differences such as identifying homeostatic versus "hyper-ramified" very challenging. In the manual classification studies surveyed by Reddaway et al., they assessed only ∼28-200 cells per animal and would have been a highly time-consuming process.^16^ Manual tracing software is the most commonly used technique for quantitative analysis of microglia morphology. Popular free and open-source tools include ImageJ plug-ins such as Simple Neurite Tracer or Analyze Skeleton. Imaris Microscopy Image Analysis software is also well known but prohibitively expensive. Most of these tools require the user to manually outline the structure of each cell. While Imaris does have built-in models that can automatically generate editable traces, these usually must be manually adjusted and require very high-quality images with little process overlap, tissue damage, and imaging artifacts. In practice this method is also profoundly time consuming and inherently subjective.^16^

Fully automated platforms for microglia morphology analysis do exist. These include tools such as 3DMorph^17^, GliaTrace^18^, MIC-MAC^19^, the Heindl et al. 3D analysis platform^20^, and a 2D analysis platform by Kozlowski et al.^21^ These tools substantially increase the number of cells that can be analyzed into the tens of thousands. However, these tools were generally not developed and tested on the kind of variable, artifact-prone images typical of the average user’s high-throughput studies. For example, 3DMorph was demonstrated on cleared tissue and CX3CR1-EGFP 2P images^17^, and the 2D method of Kozlowski et al. is tuned through a single cell-size parameter and lacks readily accessible code^21^, which may limit its generalizability across imaging conditions. MIC-MAC relies on an initial pre-processing step using Imaris.^19^ Heindl et al.’s MATLAB platform bears the closest resemblance to MDR with an even larger feature set and incorporation of nuclear co-staining. However their processing time for a single confocal imaging stack is 80 minutes (Intel Core i7 CPU and 16 GB RAM) and works primarily for 3D images.^19^ While 3D images provide more structural information than 2D images, there is still a need for robust high-throughput analysis of 2D imaging data as well.

### Here we share Microglia Data Refinement (MDR), an automated MATLAB platform, for preprocessing 2D microglia imaging data to identify individual cells and extract morphological features

The platform is open-source, highly customizable, and easy to use. Our platform stands out among others for the following advantages: 1) robust denoising and batch normalization to handle noisy, variable images, 2) extraction of 18 features describing the cellular structure, 3) soma anchored segmentation with nuclear co-staining, 4) specialized phagocytic cell handling, 5) and pairwise comparisons of every cell to remove duplicates. For an image containing ∼100-150 cells, the extraction process takes 10-15 minutes for a computer with Intel Core i7 CPU and 16 GB RAM. The processing time is dominated by the pairwise comparisons and access to more than 4 cores would significantly increase speed. Reddaway et al. argues that improved user-friendliness of these tools, such as the development of a GUI, is critical for widespread adoption by novice coders.^16^ While we agree that a GUI improves user experience, we believe that the tool has the most power when the user has complete control and understanding over how their data is being processed. Thus, we opted instead for comprehensive commenting, clear instructions for use, and an optimization mode with explanations and visualizations for parameter optimization. We hope that MDR can be used by other researchers with minimal bottlenecks to greatly expand the amount of high-quality literature on microglia morphology under various conditions.

To showcase the capabilities of MDR, we analyzed a dataset of histology images from penetrating microelectrode array implants in mouse brains. These devices hold great promise for diagnosing and treating neurological disorders^22–29^ but cause damage to the brain tissue when implanted. Microglia proliferate and migrate to the injury site to phagocytose neurotoxic waste and damaged cells and aid in the tissue repair. However, these glial cells can also become chronically activated and form a glial scar around the device.^30,31^ Numerous strategies exist to reduce the foreign body response to neural implants including modifying device properties^32–35^, employing vibrational insertion^36^, administering pharmacological treatments^37,38^, applying bioactive coatings^39–42^ to the device surface, and more. Evaluating these strategies requires robust, quantitative methods for comparing their effects on tissue integration. Thus, we sought to develop a platform for high-quality, high-throughput microglia characterization, with the goal of informing strategies that promote stable, long-term device integration. As validation of our platform, we analyzed a set of 137 Iba-1 images comprised of four experimental conditions: resection after a 4-day MEA implant, resection after a 4-week MEA implant, and the respective contralateral hemispheres of each condition as healthy control tissue. We demonstrated that this technique could resolve four unique biologically significant morphological subtypes of microglia and could further demonstrate differences in the distribution of these subtypes across the conditions. Speculating on what signals could give rise to these subtypes provided insights into how the tissue’s cellular and biochemical environment changes over the course of a chronic MEA implantation.

## Methods

### Animal surgery

All animal procedures done here were approved by the Institutional Animal Care and Use Committee of the University of Pittsburgh. Detailed procedures are described in our previously published work.^43^ For acute-timepoint surgeries, mice were sacrificed at 4 days post-surgery. For chronic-timepoint surgeries mice were sacrificed after 4 weeks. Microelectrode arrays (A1x16-5mm-100-703-CM16, 15 μm thickness) were purchased from NeuroNexus (Ann Arbor, MI). The images analyzed here are a subset of images from published work^43^ and manuscripts in preparation.

### Histology

Animals were sacrificed after 4 days or 4 weeks post implantation. Antibodies to visualize microglia (IBA-1, 1:500, NC9288364 ThermoFisher) and cell nuclei/DAPI (Hoechst 33342, 1:1000, H3570 ThermoFisher) were used for all slices analyzed in this work. Further description of histology methods can be found in our previous publications.^43^

### Confocal imaging

Imaging was performed on a confocal microscope (Olympus Fluoview 3000, Olympus Life Science, Waltham, MA) with a 20x objective. Four channels were acquired but only DAPI and Iba-1 were used for the analysis presented here.

### Image Processing

Step 0: Creating the hist-matching files: histmatching_files.m

1. Find a sample image. Ideally this should be an image with even intensity across the image, no saturation, and clearly visible microglia with defined processes.
2. Run the histmatching_files.m script, replacing the sample file paths with your own.

*Description:* This step is only recommended if you are processing multiple images. The goal of this step is to ensure that the intensity distribution of all the images match. Slight differences in staining or imaging parameters can produce differences in intensity across images. This can lead to differences in how well each image is sampled. To keep this uniform, we match all images to the intensity histogram of a sample image. This script produces two datasets. The first is the raw data rescaled to be between 1 and 0. The second is the image after a flattening filter is applied (homocorOIS).

Step 1: Extract microglia: extractMicroglia.m

1. Run extractMicroglia on your image. The required inputs include the directory containing your microglia (ie. Iba-1) and nucleus (ie. DAPI) images, the full path to the microglia image, the full path to the DAPI image, the base filename for the image series (something that the microglia and nucleus images have in common but separates them from other images), and the imaging resolution (Table 1).

**Table 1.** Input parameters for extractMicroglia. * indicates required parameters while others are optional.

| **Parameter Name** | **Description** | **Default (Ranges)** |
|---|---|---|
| image_directory* | *Required root directory that contains the images to be processed. | Not Applicable<br>(str or char) |
| microglia_path* | *Required path to the microglia channel image within the root directory. | Not Applicable<br>(str or char) |
| dapi_path* | *Required path to the dapi channel image within the root directory. | Not Applicable<br>(str or char) |
| fname* | *Required unique base name for the image that will become the subfolder name the extracted microglia images will be output to. | Not Applicable<br>(str or char) |
| pix2um* | *Required resolution conversion factor to convert pixels to microns. The units of the resolution value must be microns per pixel. | Not Applicable<br>(double) |
| iba1Thr | Adaptive threshold sensitivity for capturing the initial full cell mask. Larger values capture more pixels. | 0.1 (0-1) |
| minIba1Obj | Minimum object in the Iba1 masking to identify potential cell components (µm<sup>2</sup>) | 2.5 (>0) |
| iba1SomaThr | Intensity threshold normalized to the max image intensity for somas. Larger values capture fewer pixels. | 0.13 (0-1) |
| dapiThr | Adaptive threshold sensitivity for capturing the nuclei. Larger values capture more pixels. | 0.5 (0-1) |
| minDapiObj | Minimum object in the DAPI masking to identify potential cell components (µm<sup>2</sup>) | 3 (>0) |
| useHistMatch | Boolean for running histogram matching for batch processing. | False (true/false) |
| histMatchDir | Directory for the folder that contains your histogram matching files. | ‘ ’ |
| flatNum | The input parameter for the ‘homoCorrOIS’ function that flattens image intensities across the full image. Smaller values increase the flattening effect. | 16 (2-64 evens) |
| edgeMarginMicrons | Minimum distance the soma centroid can be from the edge of the full image output snippets in microns. | 15 |
| minSomaObj | Minimum object co-localized from Iba1 and DAPI masking to identify potential cell (µm<sup>2</sup>) | 5 (>0) |
| maxSomaEccen | A maximum cut off for the irregularity of somas captured by the iba1SomaThr. Reduces identifying artifacts as cells. Larger values allow for greater irregularity. | 1 (0-1) |
| outputSize | Size of the snippet around the center of the cells that will be extracted for processing in pixels. This should be set to be large enough to encapsulate full microglia while minimizing capturing additional microglia. | 200 |
| optimMode | Boolean for adding breakpoints and figure displays to tune parameters. | False (true/false) |

**Table 2.** Input parameters for processMicroglia. * indicates required parameters while others are optional.

| **Parameter Name** | **Description** | **Default (Ranges)** |
|---|---|---|
| image_directory* | *Required root directory that contains the images to be processed. | Not Applicable<br>(str or char) |
| pix2um* | *Required resolution conversion factor to convert pixels to microns. The units of the resolution value must be microns per pixel. | Not Applicable<br>(double) |
| minSomaAreaMicrons | Minimum soma area in µm<sup>2</sup> to pass validation. | 15 (>0) |
| gaussianSigmasMicrons | Gaussian filter inputs for noise reduction and background estimation in µm. | [1.5 50] |
| edgeMarginMicrons | Minimum distance the possible cell regions can be from the edge of the snippets in microns. Must be < 50% of the size of the snippet dimension. | 15 |
| brightCoreThr | Normalized intensity threshold for a pixel to count as a soma candidate core | 0.2 (0-1) |
| brightNeighborhoodThr | Threshold on the locally averaged intensity for soma candidates | 0.2 (0-1) |
| maxValidSomaArea | Size boundary for large soma masks in µm<sup>2</sup> that may need the soma mask to be refined. | 100 (>0) |
| phagoSomaArea | Secondary size threshold to enable specialized refining of the process in µm<sup>2</sup><sub>.</sub> | 95 (>0) |
| phagoSomaCir | Soma circularity threshold for a cell to be considered irregularly shaped and may need their process mask to be refined | 0.6 (0-1) |
| processThr | Adaptive threshold sensitivity for capturing the process mask. Larger values capture more pixels. | 0.4 (0-1) |
| phagoMaxProcessLength | Maximum length in µm of individual branches for large amoeboid cells. | 20 (>0) |
| minTotalProcessArea | Minimum area in µm<sup>2</sup> of processes to have process features. | 10 (>0) |
| optimMode | Boolean for adding breakpoints and figure displays to tune parameters. | False (true/false) |
| rerun | Boolean that should not be altered by the user. This controls the altered process for reprocessing overlapping cells. | False (true/false) |

**Table 3.**
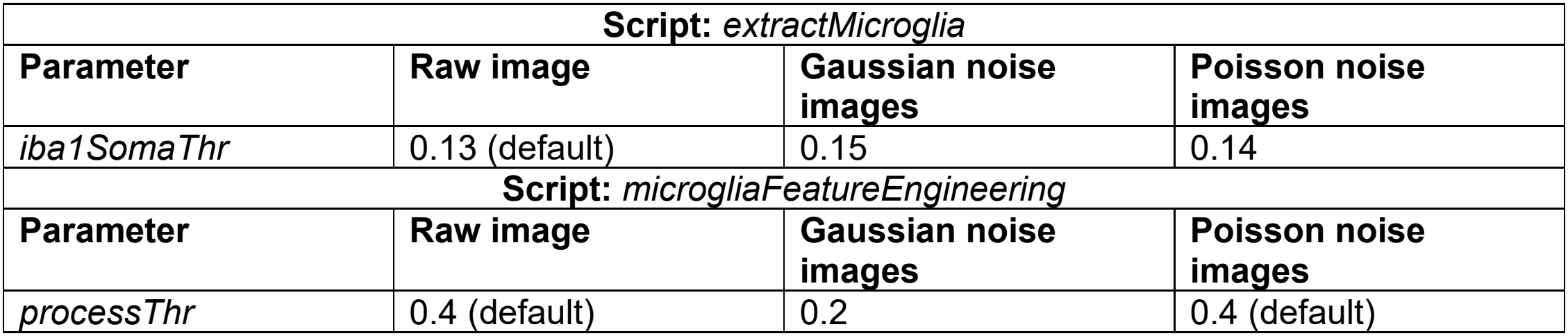
Modified analysis parameters for the noise-added images compared to the raw image. For the two scripts with modifiable parameters (extractMicroglia and microgliaFeatureEngineering) certain parameters were changed to improve analysis of noisy images. These parameter values for the three conditions (raw, Gaussian, and Poisson) are presented here.

### Description

This step takes an image with many microglia and segments out the microglia into individual snippets. The image resolution is a required user input to properly scale the size-dependent thresholds to effectively segment the microglia processes and somas. Additionally, the written function provides the ability to input custom thresholding parameters, and the optimizing mode (optimMode) provides step-by-step figure displays to inform parameter adjustments.

First, the raw image is adjusted to match the histogram of the sample image using MATLAB’s imhistmatch function. Then the image flattening function is applied it the image and again histmatched to the sample flattened image. This image is then binarized to include cell bodies and processes. Next, a nuclear stain (ie. DAPI) image is uploaded. This code uses nuclei that overlap with bright areas of microglia stain as the locus for microglia segmentation. If you do not have a nuclear stain, the code could be modified to use the microglia somas identified later in the code to form snippets rather than the co-localized nuclei. The nucleus image is flattened, binarized, and segmented into discrete nuclei using a combination of difference of the gaussian (DoG) and contrast-enhanced gaussian filtering followed by watershed thresholding. We have found that a constant set of sigma values (1μm to reduce noise and 30μm for background estimation) for this step provided consistent results. In later steps we have built in sigma parameters that can be tuned in the later steps when the individual snippets will be processed and re-filtered. To identify the cell bodies in the microglia image, the image is binarized using a higher threshold (iba1SomaThr) to identify the brightest regions. The resulting binary image is processed with additional size exclusion and dilating and eroding steps to remove small objects (‘minSomaObj’, 5 μm^2^ area) and separate nearby merged regions respectively. Cell bodies less than 15 μm (‘edgeMarginMicrons’) from the edge of the image are removed to avoid analyzing cells that are partially cropped out of the image. The nuclei mask is compared to the soma mask to identify microglia within the imaging plane. Each nucleus is assigned to its closest soma. If a soma has multiple nuclei, only the nuclei that have the greatest overlap are kept. To extract each cell for analysis, a snippet is made of the raw image and cell mask. By default, the image output size for each cell is 200x200 px or 125x125 µm (Resolution 0.621 μm/px). Each snippet is first captured with the soma centroid positioned in the center. Then an additional set of raw and cell mask snippets are made that are aligned with the centroid of the entire cell mask. When needed, additional zero padding is added to the snippets to maintain a uniform output size and avoid indexing errors. To check for possible duplicates, a pairwise mask comparison is used to remove overlapping binary masks. Depending on the number of cells in the image, this may be a time-consuming step. If the parallel processing add-on is installed, the code can increase the speed using the parfor loop. However, if the add-on is not installed the code will fall back to use a normal for loop. Each image is saved with the per-image microglia ID and the coordinates of the snippet centroid.

Step 2: Microglia morphological features: microgliaFeatureEngineering.m and processMicroglia.m

1) Run microgliaFeatureEngineering on your image. The only required inputs are the image directory containing the extracted microglia and the resolution.

*Description:* The microgliaFeatureEngineering function is a wrapper that runs the processMicroglia function, checks for overlapping cells, and formats the saved outputs for each cell. Given the directory of the extracted microglia output from step 1, each cell mask is validated. Similar to the extractMicroglia function, optional parameters can be adjusted, and the optimizing mode (optimMode) provides step-by-step figure displays.

Each cell mask is refined to separate the cell soma and the cell processes. The soma mask is obtained by average filtering and adaptive thresholding to identify the central cell soma. Exceptionally large somas (>100 μm^2^) are further scrutinized to check if bright processes were merged into the mask. Next to isolate the cell processes, the raw image is contrast enhanced using the MATLAB ‘adapthisteq’ function which increases the contrast of localized features while minimizes over-amplification of noise. The image is binarized using an adaptative threshold that excludes the cell soma. Objects on the image border and small specks are removed and small gaps are closed. Processes close to the soma are strengthened in the binary mask. Weaker connections throughout the rest of the mask are broken. Any extraneous branches disconnected from the soma are removed from the masks. The final full cell mask is the union of the soma and processes mask. Before skeletonization an additional check is made for cells that have larger (>95 μm^2^), irregularly shaped somas (circularity index < 0.6) while having few or small processes. This is a common morphology for highly phagocytotic microglia but may need further refining to distinguish the soma from the processes. If eroding the soma mask by 1pixel resulted in the mask splitting into multiple regions, then the soma mask is recreated using the region closest to the center of the image snippet. Additionally, if eroding the soma mask increased the number of separate processes emerging from the soma, then the cell process mask is recreated. Lastly, cells with large somas are assessed for individual branch length. Long processes (>20 μm) attached to large amoeboid somas (>95 μm^2^) are often artifacts from nearby processes of other cells. When the branch intersections are removed from the skeleton, branches longer than the phagoMaxProcessLength parameter will be removed along with any branches that become disconnected from the soma.

To maintain the contact points and separation of the cell processes, the skeleton is created in two steps. First, the full cell mask is skeletonized using the MATLB ‘bwmorph’ function. Then all portions of the skeleton within the soma mask are removed. The number of separate processes is identified as the number of processes extending from the soma boundary. This skeletonization and feature engineering method also prevents issues caused by intersecting branches of processes as the individual processes are tracked from the soma, so intersections are identifiable. Once all microglia within the image are processed, the validated cells are checked for overlaps. In overlapping masks, the somas take priority over processes from other cells. In the case of cells having overlapping processes, the preceding cell’s process mask is prioritized. These cells are then reprocessed to with their new adjusted masks.

Finally, the wrapper function formats the computed features for each cell and compiles them into a csv file. Additional data and individual branch stats are stored in ‘mData.mat’. The final mask for each validated cell is saved as a 3-channel tiff with the cell skeleton, soma mask, and full cell body mask. Cells that do not pass the validation steps will have their data populated with NaN. Sample python code is provided to extract this data.

Columns in microgliaFeatures.csv

1) **Cell ID:** The ID number for the skeletonized microglia. This ID number matches with the microglia in microgliaFeatures.csv and microgliaFeatures_final.mat

2) **Microglia ID:** This is an ID number that was created during the Extract Microglia process. This ID number can be used to match the skeletonized microglia and its features to the raw image saved in the microglia folder.

3) **X coordinate:** X coordinate for the cell centroid

4) **Y coordinate:** Y coordinate for the cell centroid. *Note that the image gets flipped along the horizontal access during the processing. To map the skeleton onto the original image the raw image or the skeleton map will need to be translated across the horizontal access*.

5) **SomaArea:** Area of cell body in pixels

6) **SomaCircularity:** Circularity index of cell body (maximum circularity is 1)

7) **CellArea:** Area of cell body and skeletonized branches in pixels

8) **ConvexArea:** Area of smallest convex region that encloses the entire cell in pixels

9) **Eccentricity:** Eccentricity of the ellipse formed by the entire cell. Eccentricity is the ratio between the foci of the ellipse and its major axis length (0 is a perfect circle, 1 is a line)

10) **MajorAxisLength**: Length of the major axis of the ellipse formed by the cell

11) **MinorAxisLength:** Length of the minor axis of the ellipse formed by the cell

12) **AspectRatio:** Major axis length divided by minor axis length

13)**CellCircularity:** Circularity of the convex image of the cell

14) **AverageBranchDist:** Mean number of branch intersections across Sholl radii (high value means highly ramified)

15) **maxBranchDist:** Sholl radius (ring number) with most branch intersections

16) **SeparateProcesses:** Number of primary processes leaving the soma

17) **AllProcessLength:** Number of pixels in skeletonized processes

18) **AverageBranchpPerProcess:** Average number of branches per primary process

19) **TotalBranches:** Sum of all branch points across all processes

20) **AverageProcessLength:** Average primary process length in pixels

21) **AverageDistalLength:** Average distance from soma that each primary process reaches

22) **ProcessAngleVariance:** Variance in the process angle relative to the soma. Lower variance indicates more polarized processes.

Step 3: Data cleaning and clustering

After the data has been processed for all images, the analysis techniques and data cleaning methods are up to the user. In this work, we did the following:

1. Compiled data from all microglia into one table.
2. Removed all rows with NaN or Inf values for any feature as this indicates that the skeleton was not formed properly or could not provide interpretable data.
3. Added group labels to the data (ie. acute vs chronic, contralateral vs implanted) based on indicators in the filename.
4. Z-score normalization of all features that aren’t already an index between 0 and 1 (all features except *SomaCircularity, Eccentricity, AspectRatio*, and *CellCircularity*)
5. Multiplied *SomaArea* by 2 to slightly increase the weight of soma area in clustering (soma features are underrepresented compared to process features)
6. Removed features to improve clustering results (here we removed features that had low feature importances in PCA or were redundant). *a.* Features removed: *Eccentricity*, *CellCircularity*, *CellArea*, *MajorAxisLength*, and *MinorAxisLength*.
7. PCA decomposition and gaussian mixture model (using first two principal components) to identify clusters.

For noise-handling validation, Gaussian and Poisson noise were added to a sample image. Both were generated using MATLAB’s imnoise function after the images were normalized to be between 0 and 1. 20 images were generated per noise condition. For the Gaussian noise generation, the mean was 0 and variance was 0.0015. Default parameters were used for the pristine image analysis. Parameters that were modified for the noisy images for the extractMicroglia and the microgliaFeatureEngineering scripts are presented below.

## Results

### Noise-handling validation

A key feature lacking in many existing microglia morphology analysis pipelines is the ability to easily handle imperfect images. We expect that the MDR platform’s robust image smoothing and normalization, combined with highly customizable initial conditions, will enable fast, high-throughput analysis of images with typical levels of uneven illumination and noise, without compromising data quality. To validate this, we artificially generated noise on a sample image, ran the noisy images through our platform after parameter optimization, and compared the processing of these images to the raw image. We generated 20 images with additive Gaussian noise (zero mean, variance = 0.0015, images normalized to [0, 1]) and 20 images with Poisson noise (peak intensity scaled to X photons per pixel). Gaussian noise models detector noise such as thermal and read noise or high-gain amplification, whereas Poisson noise models low-photon conditions such as short exposure or dim samples. For each comparison (raw vs Gaussian, raw vs Poisson), all features for all cells processed per image were normalized using pooled min-max scaling. The average feature value per image was calculated. Fig. 3A-B. presents the average feature value per noisy image plotted against the average feature value for the pristine (raw) image. The concordance correlation coefficient (*ρ_c_*) is presented for each comparison. This statistic measures how well the points fall along the 1:1 line where a *ρ_c_* value of 1 would indicate perfect agreement. Both sets of noisy images have a high *ρ_c_* (Gaussian noise: 0.996, Poisson noise: 0.998), demonstrating that with some parameter adjustments the MDR platform was able to generate very similar cellular extractions from the noisy images compared to the raw. The Gaussian noise generation was inherently more variable than the Poisson, hence the greater spread in average feature value. Sample images of the raw and noisy data are presented below. Fig. 3C shows the Iba-1 images and Fig. 3D. shows the DAPI images.

**Figure 1.**
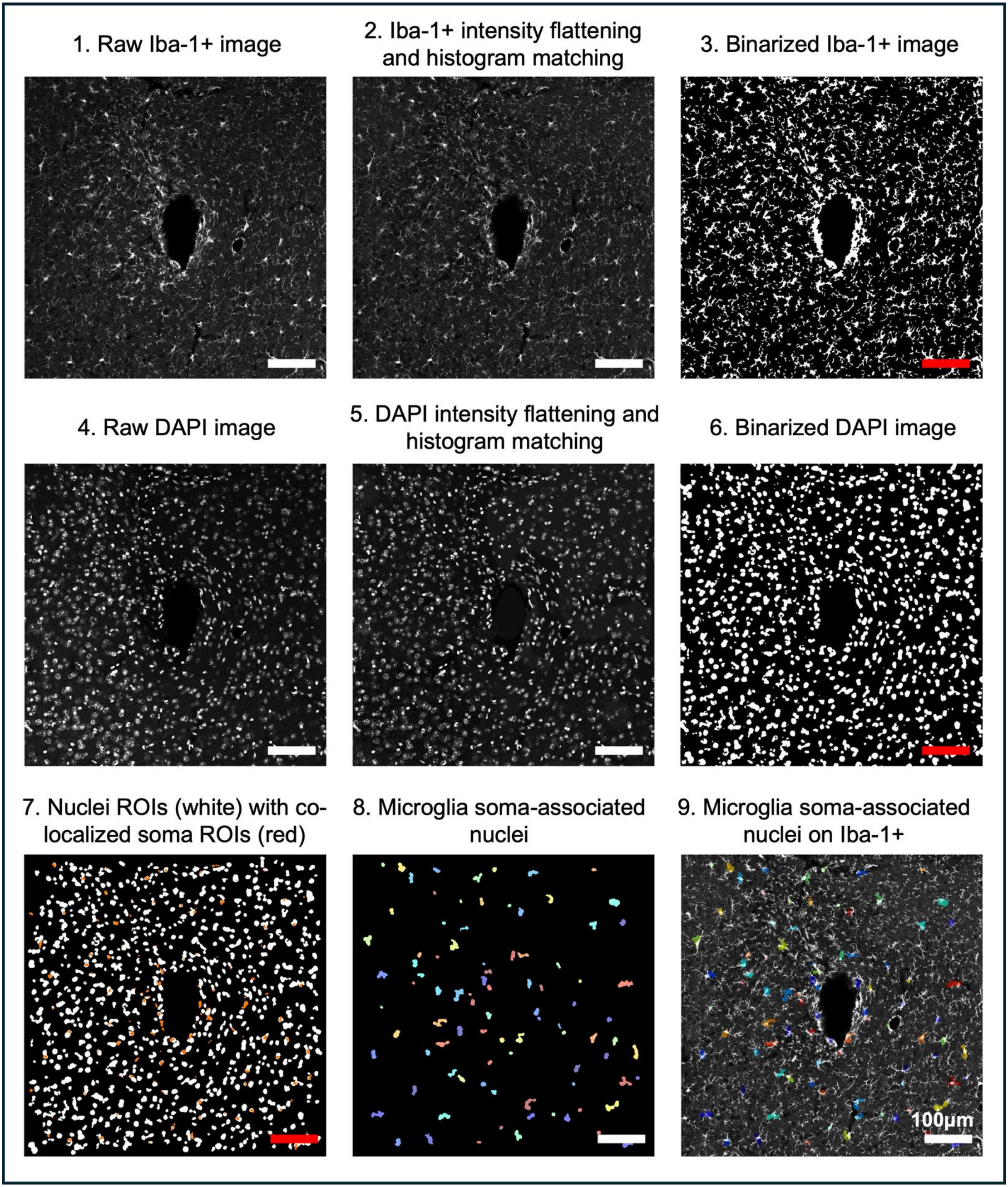
Workflow for automated microglia extraction. Representative images illustrating the key processing steps in the extractMicroglia function applied to a sample Iba-/DAPI stained image. Scale bar is 100 µm for all images.

**Figure 2.**
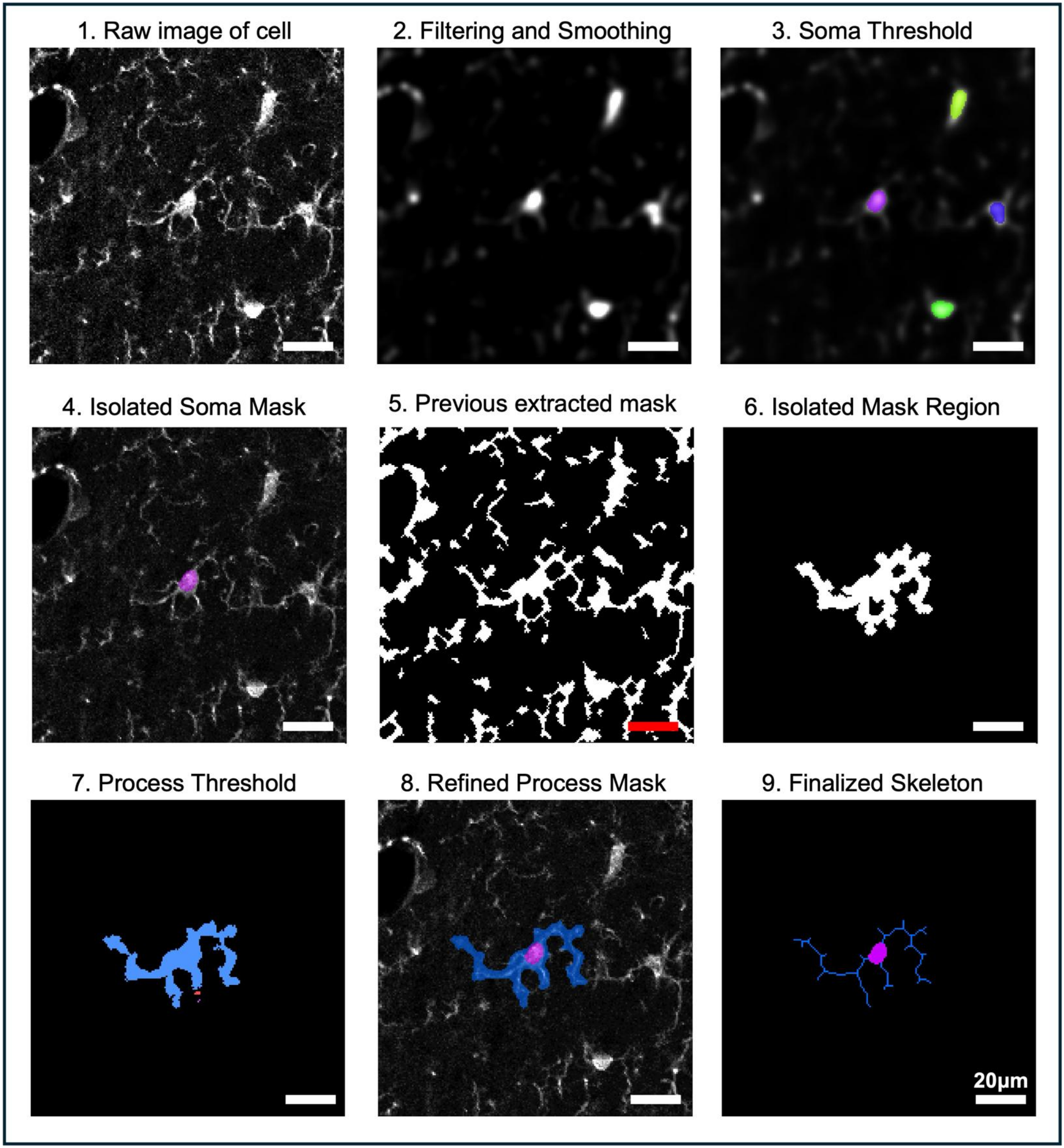
Workflow for microglia skeletonization. Representative images depicting the conversion of a single microglia image into a soma and process skeleton. Scale bar is 20 µm for all images.

**Fig. 3:**
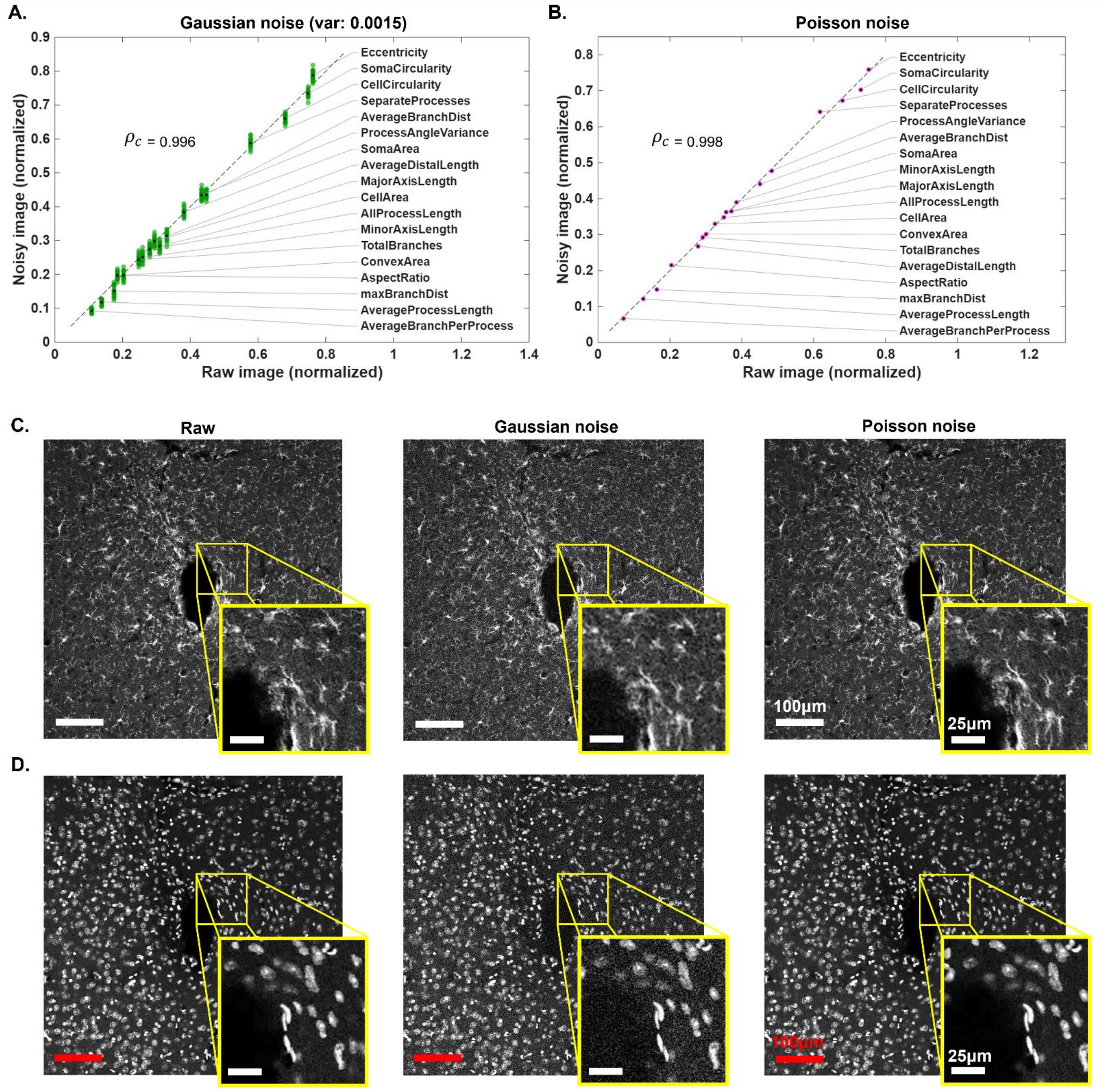
Noise-handling validation. A)-B) Comparison of average feature value per noisy image compared to the raw/pristine image. Each datapoint represents a single noisy image. For each datapoint, the x-axis value is the average value of that feature in the raw image and the y-axis value is the average value of that feature in the noisy image. Thus per feature there are 20 points for all 20 noisy image instances. The concordance correlation coefficient is presented for the comparison between the noisy images and the raw as ρ_c_ . C) The raw Iba-1 image, a sample Gaussian noise added Iba-1 image, and a sample Poisson noise added Iba-1 image. D) The raw DAPI image, a sample Gaussian noise added DAPI image, and a sample Poisson noise added DAPI image. Scale bar is 100 µm for all full-size images. Scale bar is 25 µm for all zoomed-in inset images.

### Clustering and features per cluster

PCA decomposition and clustering using a Gaussian Mixture Model yielded four clusters with biological significance (Figs. 4A-B). Every feature was highly significantly different for all subtype comparisons indicating that the clusters had distinct morphological differences. The clusters were named type 1, type 2, type 3, and type 4 microglia and assigned potential functions based on their morphological characteristics.

**Fig. 4:**
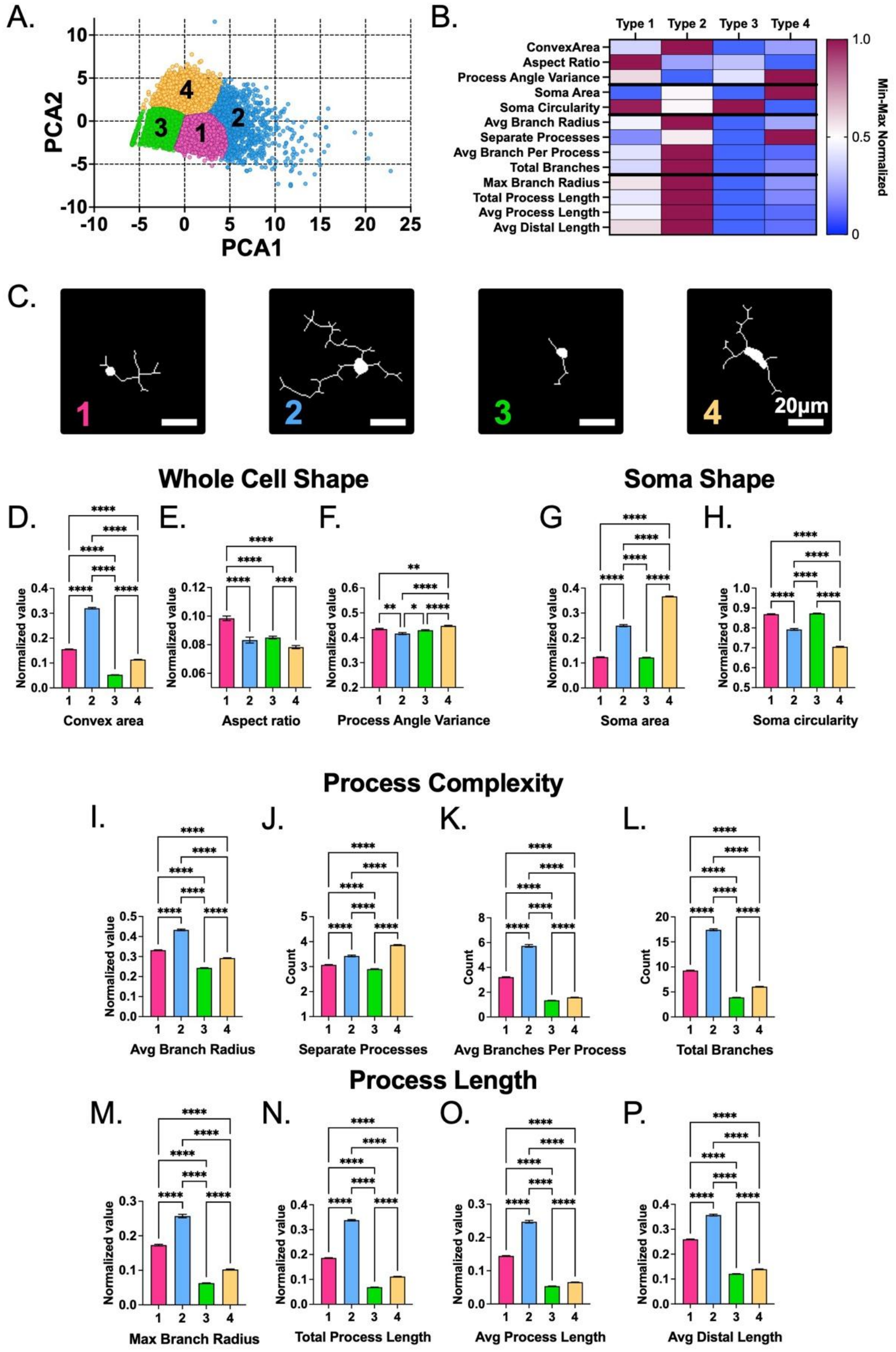
Clustering and features per cluster. A) PCA plot of all microglia with clusters denoted by color and label. B) Heat map for visualizing feature differences per cluster. C) Sample microglia skeletons per cluster. D-P) Average feature per cluster. One-way ANOVA with Tukey’s multiple comparisons test was used for statistical analysis, *p<0.05, **p<0.01, ***p<0.001, ****p<0.0001. Data is mean±SEM. Scale bar is 20 µm for all images.

Type 1 microglia have moderate area surveilled (*convex area*, Fig. 4C), small and highly circular soma (Fig. 4F-G), low-moderate number of main processes (Fig. 4I), and moderate branching (Fig. 4HK). Low-moderate values for process length features (Figs. 4M-N) but high-moderate values for average distal length (Fig. 5O) further indicate that the processes surveil a moderate area but are not complex/highly branched. We labelled this type “homeostatic.”

**Fig. 5:**
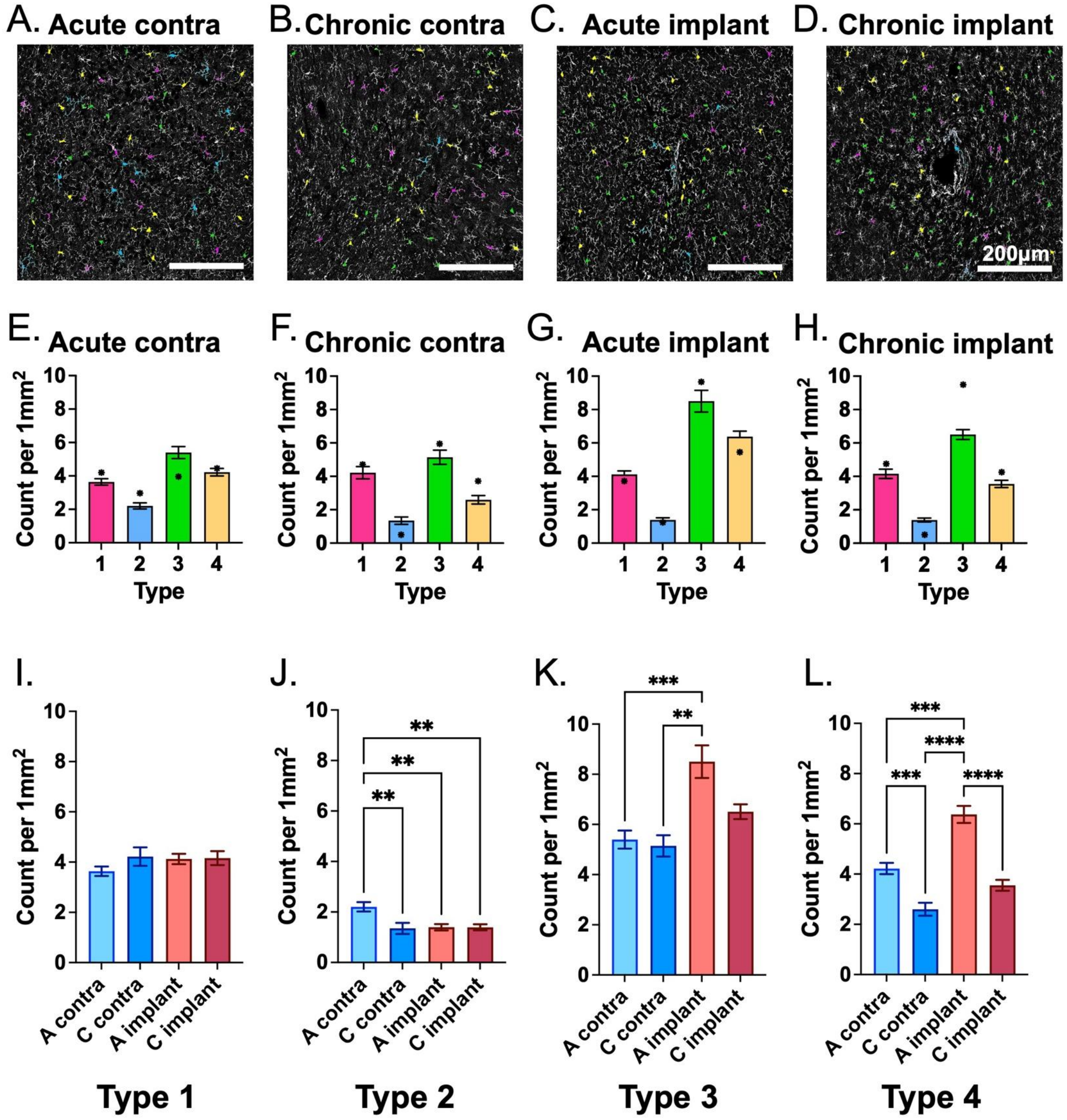
Microglia morphological responses to acute vs. chronic MEA implant. A)-D Sample Iba-1 images per group with skeletons overlayed and colored based on cluster identity (pink: type 1, blue: type 2, green: type 3, yellow: type 4). E-H) Average cell-count per mm^2^ separated by cell type for each group. Asterisks show the actual cell count for the sample images displayed in A-D). I-L) Average cell-count per mm^2^ separated by group for each cell type. Kruskal-Wallis with Dunn’s multiple comparisons test was used for statistical analysis, *p<0.05, **p<0.01, ***p<0.001, ****p<0.0001. Data is mean±SEM. Scale bar is 200 µm for all images.

Type 2 microglia have the highest area surveilled (Fig. 4C), evenly spread processes (lower *aspect ratio* and *process angle variance*, Fig. 4D-E), and slightly increased number of very long and highly branched primary processes (Fig. 4H-O). The high value for *Max Branch Radius* (Fig. 4L) emphasizes that these microglia are extending their processes to gather information from regions far from the cell body. These features indicate an activated subtype performing damage surveillance in response to inflammatory chemical signals such as ATP and nitric oxide. The P2Y12 receptor is highly indicated in this process.^44,45^ We labelled this type “activated and surveilling.”

Type 3 microglia have an extremely small area surveilled (Fig. 4C), small and highly circular soma (Fig. 4F-G), higher process directionality (Figs. 4E), and a moderate number of short, primary processes with minimal branching (Figs. 4H-O). These features are indicative of migrating microglia which retract their processes except those required for guidance in order to migrate to the site of damage. Adenosine A_2A_ receptors are indicated in process retraction and migration in microglia and high amounts of this phenotype could suggest the presence of metabolic stress.^45,46^ We labelled this type “migrating.”

Type 4 microglia are most clearly characterized by their very large (Fig. 4F) and irregularly shaped somas (Fig. 4G). They exhibit a high number of primary processes (Fig. 4I), low-moderate branching (Fig. 4H, J-K), and low process length (Fig. 4L-O). We labelled this type “phagocytic.”

These clusters go beyond simple binary and trinary classifications of microglia as homeostatic (ramified) and activated (ameboid), or M0 (resting), M1 (pro-inflammatory), and M2 (anti-inflammatory). Moreover, these classifications are less subjective than manual classifications and are highly nuanced (13 features are used to separate them).

### Case study: Acute vs. Chronic MEA implant

The tissue response to implanted MEAs provides valuable insight into the biological factors that lead to device failure. In addition to quality metrics from recorded electrophysiology and electrochemical characterization, characterizing the tissue changes over time can guide strategies for mitigating inflammation such as drug delivery and identify critical time-windows tissue healing. Knowing the progression of the tissue response to implanted MEAs over time can also help compare the injury response in altered conditions such as animals with disease phenotypes such as the clockΔ19 model.^47,48^ Here we compare data from animals implanted with single-shank silicon NeuroNexus microelectrode arrays for four days before sacrifice (acute) and animals implanted for four weeks (chronic).

Figs. 5A-D are representative images from the four experimental groups with microglia skeletons mapped onto the image and colored by cluster identity (as defined in figure 4). Figs. 5E-H are the mean number of cells per cluster for each group with the actual number of cells in the representative images shown with black asterisks. Figs. 5I-L show the same data grouped by cell type for comparisons across experimental groups. Type 1 (homeostatic) microglia have no difference in cell counts per group (Fig. 5I). Type 2 microglia (activated and surveilling) are significantly elevated only in the acute contralateral condition (Fig. 5J). This interesting result may suggest that at acute stages of injury there are whole-brain inflammatory signals that are triggering activation from distant brain regions. This would also suggest that a localized injury such as probe implant may be affecting many more aspects of the entire brain beyond the peri-implant region. The absence of type 2 elevation in the acute implant condition may be due to the favoring of type 3 (migrating) and type 4 (phagocytic) microglia which are more directly responsive to the foreign body and the tissue debris (Fig. 5K-L). We see elevated type 4 cell counts in the acute implant condition compared to the contralateral, and overall higher counts for both acute conditions compared to the chronic (Fig. 5L). We do not see any significant difference between the chronic implant and the contralateral conditions. Overall, this suggests that the acute response to implanted electrodes at the peri-implant region is dominated by phagocytosis of cellular debris and dead cells as well as potential attempts at phagocytosing the implant itself. By chronic timepoints the cellular debris may have been cleared, reducing the number of type 4 microglia. The acute implant also has much higher levels of type 3 microglia (migrating) (Fig. 5K). This coupled with the type 1 microglia distribution suggests that much of the activated microglia near the peri-implant site are not local but microglia that have migrated from elsewhere in the brain. This is further supported by the type 2 microglia distribution which demonstrates potential whole-brain signaling after implantation.

## Discussion

We have presented a straightforward and high-throughput method for high-dimensional classification of microglia morphology. The manual tunability of cell identification, soma identification, and process skeletonization parameters offers many of the advantages of manually tracing out skeletons while dramatically improving the throughput. Accuracy of the microglia identification and skeletonization is reinforced in multiple steps including matching cell somas with cell nuclei and duplicate removal. The optimization mode and high degree of straightforward customization allows for robust accommodation of noisy images. Batch processing of all microglia within a single image is already built into the scripts and hands-free batch processing of multiple images is easily implemented.

18 features describing the overall cell shape, soma, and processes allow for more nuanced classification of microglia morphological states beyond “ameboid vs ramified.” In turn, the distribution of these different microglial morphological states can provide insights into how injury and disease states affect neural tissue.

In the dataset presented here, we identified four distinct morphological types based on 13 features (Fig. 4). Type 1 was characterized by overall moderate features and simple processes and described as “homeostatic.” Type 2 was highly branched and described as “activated and surveilling.” Type 3 was very small and minimally branched and described as “migrating.” Type 4 had very large somas and was minimally branched and described as “phagocytic.” Users are welcome to use this framework for describing microglia although different tissue conditions may produce additional microglia subtypes not identified here.

To explore the usefulness of this framework in a practical application, we examined the distribution of these four microglial subtypes in brain tissue with and without MEA implants. In Fig. 5 we compared the microglial activation response at acute (4-days) and chronic (4-weeks) timepoints. We observed that at the acute timepoint the microglial response was dominated by high microglial migration, increased process development in the contralateral hemispheres, and an increase in phagocytic microglia. At the chronic timepoint these phenotypes had returned to lower counts where the implant condition matched the contralateral.

## Conclusion

Manually morphology tracing is a major bottleneck for research into glial cells. The freely available code here is a robust, highly customizable, automated, high-throughput, and multidimensional pipeline for 2D analysis of microglia morphology. However, there are several limitations to this pipeline: 1) The skeletonization is two-dimensional and therefore does not capture processes that are outside of a single focal plane and 2) the skeletonization process eliminates information about process thickness and spininess. The first point can be addressed in future work by modifying the process to accept 3D z-stack images from 2-photon imaging or histology images after tissue clearing. The second point could be addressed by analyzing the raw image snippet of the cell in addition to its skeleton. In the future time-series data from live cell / in-vivo 2-photon imaging could also be incorporated to incorporate features describing cell motility and process retraction/expansion. The code can be easily expanded to examine morphological states of astrocytes. Lastly, here we have presented microglia sorted into four categories, but it may be useful to employ other methods to evaluate morphology on a spectrum such as by plotting cellular trajectories through PCA space. Ultimately, we hope the methods presented here allow for widespread exploration of high-throughput microglia morphology analysis, particularly in conjunction with other high-throughput techniques such as spatial transcriptomics.

## Data and code availability

MDR is open source and freely available at https://github.com/NTE-Laboratory/MDR under the MIT license. The release version v1.0.1 is described in this paper has been archived on zenodo and can be found at https://doi.org/10.5281/zenodo.25396790. Processed data is available in the repository. Raw data will be made available on request.

## Ethics statement

All animal procedures done here were approved by the Institutional Animal Care and Use Committee of the University of Pittsburgh.

## Acknowledgments

This work was funded by the following grants: National Institute of Health (NIH) R01 NS136622, NIH Ruth L. Kirschstein National Research Service Award (F31DE035400, PI: Sharada Narayanan) to SN, and National Science Foundation Graduate Research Fellowship to AG.

